# Sorbs2 Deficiency Promotes Atrial Fibrosis and Atrial Fibrillation through Fibroblast Dysfunction and IL-6/STAT3 Signaling Activation

**DOI:** 10.64898/2026.12.02.770831

**Authors:** Tian Zou, Xiaowei Xiong, Xiaojing Sun, Brooke R. Laabs, Richard C. Daly, Kevin L. Greason, John M. Stulak, Paul C. Tang, Philip J. Spencer, Phillip G. Rowse, Joseph J. Maleszewski, Yong-Mei Cha, Samuel J. Asirvatham, Hon-Chi Lee, Tong Lu

**Author notes:** Correspondence: Tong Lu, MD, PhD. Department of Cardiovascular Medicine, Mayo Clinic, 200 First Street SW, Rochester, MN 55905, USA. Authors equally contribute to this work (Tian Zou, Xiaowei Xiong, Xiaojing Sun).

## Abstract

**Aims:** Loss of sorbin and SH3 domain-containing protein 2 (Sorbs2) causes pronounced atrial remodeling and fibrosis; however, the underlying mechanisms remain poorly understood.

**Methods:** Using electrophysiological and molecular approaches, we investigated the effects of Sorbs2-deficiency on atrial structural remodeling and atrial fibrillation (AF).

**Results:** At 4 months, global *Sorbs2* KO mice developed marked atrial enlargement, extensive fibrosis, delayed atrial conduction, and spontaneous AF. Compared with wild-type controls, *Sorbs2* KO atria showed reduced action potential upstroke velocity and prolonged action potential duration and refractory period, accompanied by increased collagen deposition, decreased matrix metalloproteinase levels, and increased tissue inhibitors of metalloproteinases, indicating abnormal electrophysiological properties and impaired extracellular matrix (ECM) turnover. Connexin 43, connexin 40, and desmoglein-2 expressions were reduced, whereas interleukin-6 (IL-6) receptor expressions were increased, suggesting disrupted cardiomyocyte-fibroblast signaling and cell-cell communication. Atrial fibroblasts isolated from *Sorbs2* KO mice exhibited impaired migration and increased IL-6 production, consistent with a hypersecretory phenotype. Despite pronounced fibrosis, the expressions of transforming growth factor-β1, α-smooth muscle actin, and periostin were reduced, whereas phosphorylated STAT3 levels were markedly increased, supporting activation of IL-6/STAT3 signaling. Importantly, Sorbs2 protein levels were significantly reduced in the atrial appendages obtained from patients with diabetes mellitus, especially those with AF, compared to non-diabetic subjects underwent coronary artery bypass surgery.

**Conclusions:** Sorbs2-deficiency promotes atrial structural and electrical remodeling through fibroblast dysfunction, enhanced IL-6/STAT3 signaling, and impaired ECM turnover. These findings identify Sorbs2 as a regulator of atrial structural and electrical integrity and reveal a potential noncanonical mechanism linking Sorbs2-deficiency to cardiac fibrosis, electrical heterogeneity, and arrythmias in atria.

**Graphic Abstract:** 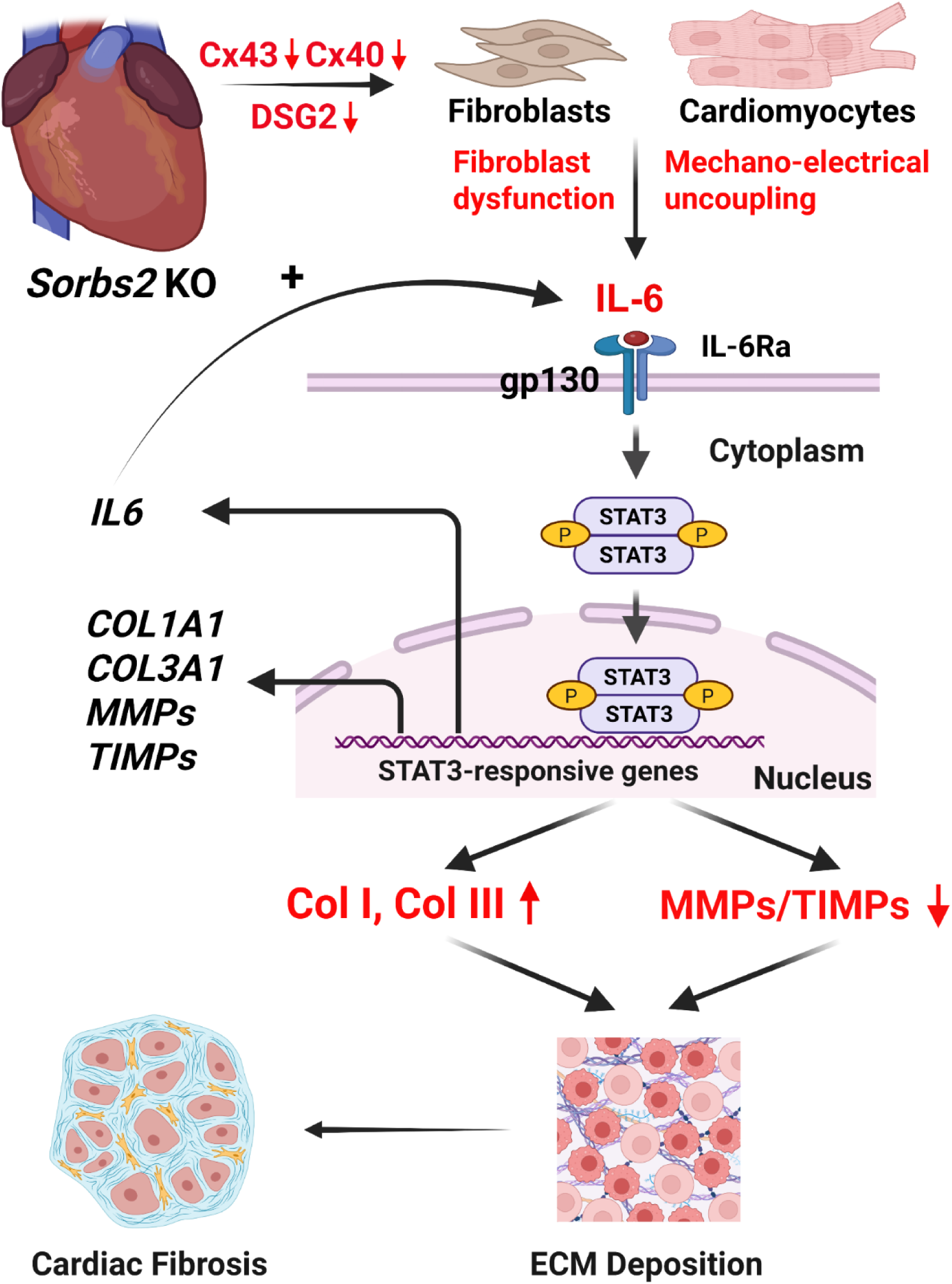

## INTRODUCTION

Atrial cardiomyopathy is an atrial myocardial disorder characterized by electrical, structural, and mechanical remodeling of the atrial myocardium, resulting in impaired atrial function and increased risks of atrial fibrillation (AF) and thromboembolic events, including stroke.^1^ Extensive deposition of extracellular matrix (ECM) proteins and progressive atrial fibrosis are the hallmarks of structural remodeling in atrial cardiomyopathy.^2,3^ Despite substantial advances in cardiac fibrosis research, the molecular mechanisms leading to atrial fibrosis remain incompletely understood, particularly in diabetes mellitus (DM), a well-recognized risk factor for atrial fibrosis and atrial cardiomyopathy.^4,5^

Cardiac fibroblasts are the primary producers of ECM proteins, including collagen type I (Col I) and collagen type III (Col III), and play a central role in regulating ECM homeostasis.^6^ Fibroblast activation is governed by several pro-fibrotic signaling pathways, including the transforming growth factor-β1 (TGF-β1)/Sma- and Mad-related protein (Smad) pathway, which promotes fibroblast activation and myofibroblast differentiation,^7^ and the Janus Kinase (JAK)/signal transducer and activator of transcription 3 (STAT3) pathway, which directly regulates downstream gene expression involved in collagen synthesis and ECM accumulation.^8^ ECM homeostasis is also controlled by the balance between matrix metalloproteinases (MMPs) and tissue inhibitors of metalloproteinases (TIMPs). The former degrades ECM proteins, whereas the latter inhibits MMP-mediated ECM degradation. Disruption of the balance between ECM synthesis and degradation leads to excessive ECM accumulation in the myocardial interstitial space, promoting pathological structural remodeling of the heart.^9–11^

Connexin 43 (Cx43) and connexin 40 (Cx40) are important mediators of intercellular communication among cardiac cell types. Cx43 is highly enriched at the intercalated discs (ICDs) of atrial and ventricular cardiomyocytes, whereas Cx40 is predominantly expressed in atrial cardiomyocytes and specialized components of cardiac conduction system. Both Cx40 and Cx43 are essential for gap-junctional communication, enabling the transfer of ions and small signaling molecules between adjacent cells, thereby coordinating cardiac electrical propagation and mechanical contraction.^12,13^ Additionally, Cx43 is also expressed in cardiac fibroblasts, contributing to fibroblast-fibroblast and fibroblast-cardiomyocyte communication and affecting electrical conduction and structural remodeling.^14–16^ Importantly, Cx expression and gap-junction organization are dysregulated in response to cardiac injury. Alteration of Cx40 and Cx43 expressions compromises intercellular communication, leading to abnormal fibroblast activation, fibrosis, and electrical heterogeneity.^13,16,17^

Sorbin and SH3 domain-containing protein 2 (Sorbs2) is a cytoskeletal protein that is highly expressed in cardiac tissue. Cardiac Sorbs2 is particularly localized to the ICDs and Z-discs, where it interacts with cytoskeletal proteins, cell junctional complexes, and signaling transduction to regulate cell adhesion, mechano-electrical coupling, and structural integrity.^18^ We have reported that *Sorbs2* knockout (KO) mice exhibited cardiac chamber enlargement, impaired contractile function, severe cardiac fibrosis, and fatal arrythmias.^19,20^ Moreover, cardiomyocyte-specific *Sorbs2* KO disrupts integrin interactions and upregulates collagen expression with exacerbation of the cardiac fibrotic response in a pressure-overload mouse model.^21^ Despite these initial reports, the pathological roles of Sorbs2 deficiency in atrial fibrosis remain largely unknown. In this study, we investigated the molecular mechanisms underlying Sorbs2 deficiency-induced structural remodeling in atrium.

## METHODS

The data and methods used in the analysis that support the findings of this study are available from the corresponding authors on reasonable request. All RNA-sequencing data have been deposited in the National Library of Medicine BioSample Database (https://www.ncbi.nlm.nih.gov/biosample) under accession number: SRR27311993, SRR27311990, SRR27311987, SRR27311992, SR27311989, SRR27311994, SRR27311991, SRR27311988.

### Human Atrial Specimens

Atrial appendages were obtained from 36 patients with diabetes mellitus (DM) and 32 non-diabetic controls undergoing coronary artery bypass grafting (CABG) surgery at Mayo Clinic in Rochester, Minnesota, from 2022 to 2026. Exclusion criteria included congenital or rheumatic heart disease, uncontrolled hypertension (>160/90 mmHg), severe left ventricular systolic dysfunction (LVEF <40%), advanced renal dysfunction (eGFR <30 mL/min/BSA), thyroid diseases, and other vulnerable conditions. All participants provided written informed consent, and the study was approved by the Mayo Clinic Institutional Review Board (IRB#10-002575).

### Animals

Global *Sorbs2* KO mice (B6N(Cg)-*Sorbs2^tm1.1(KOMP)Mbp^*/J, stock no. 031562) and their wild type (WT) control mice (*C57BL/6J*) were obtained from The Jackson Laboratory and bred at the Animal Center of Mayo Clinic in Rochester as previously described.^19,20^ Both male and female mice were used to ensure near-equal representation of both sexes. Mice at age of 4∼5 months were sacrificed by intraperitoneal injection of ketamine (100 mg/kg) and xylazine (10 mg/kg). After induction of general anesthesia, the hearts were rapidly excised, and the atria were collected for experiments. All experimental protocols were approved by the Mayo Clinic Institutional Animal Care and Use Committee (IACUC # A00002149) and followed the guidelines of the National Institutes of Health (NIH) Guide for the Care and Use of Laboratory Animals.

### Electrical Physiology

Action potentials (APs) were recorded from the endocardial surface of freshly isolated atrial preparations using standard microelectrode techniques.^20^ After 30 min of equilibration with the Tyrode’s solution containing (in mM): NaCl 129, KCl 4, NaH_2_PO_4_ 0.9, NaHCO_3_ 20, CaCl_2_ 1.8, MgSO_4_ 0.5, and glucose 5.5 equilibrated with 95%O_2_+5%CO_2_ (pH=7.4) at 3 ml/min at 37 °C, the tissues were paced at a cycle length of 200 ms and APs were recorded using a Duo 773 amplifier (World Precision Instruments LLC.). Membrane resting potential (RP), action potential amplitude (APA), action potential durations at 90% repolarization (APD_90_), the maximal upstroke velocities (V_max_), and effective refectory period (ERP) were determined.

### Masson’s Trichrome Staining and 3-Dimensionally Quantification

Both mouse left atrium (LA) and right atrium (RA) were fixed in 10% formalin for at least 48 h, paraffin embedded, and then serially sectioned at a thickness of 5-6 μm. Sections were sequentially stained with Weigert’s iron hematoxylin for nuclei, Biebrich scarlet-acid fuchsin for cytoplasm, and aniline blue for collagen fibers. Stained sections were dehydrated, cleared, and cover-slipped for light microscopy. Collagen deposition was quantified by thresholding the blue channel to produce a binary mask corresponding to the fibrotic region. The total atrial fibrotic area was calculated by summing the fibrotic areas across consecutive serial sections according to the following formula:^22,23^

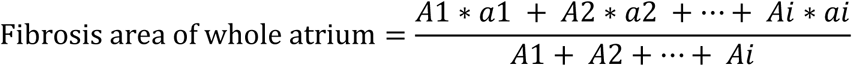

Where, *Ai* is the total atrial area and *ai* is the fibrotic area measured on the *i*-th section. The resulting value represents the proportion of atrial tissue occupied by fibrosis for each heart and was used for subsequent statistical comparisons.

All image acquisition and quantitative analyses were performed using ImageJ software (NIH).

### Isolation of Primary Fibroblasts from Adult Mouse Atria

Atrial fibroblasts were isolated as we previously described.^24^ LA and RA tissues were quickly removed from the heart, placed in ice-cold phosphate-buffered saline, and then minced into small fragments and subjected to enzymatic dissociation in collagenase II (100 U/mL; Worthington Biochemical Corp.) and 2.5% trypsin (Thermo Fisher Scientific, Inc.) at 37°C under gentle agitation. Digestion was carried out in 7-10 sequential 10-min cycles, with the supernatant collected after each cycle. The pooled cell suspensions were neutralized with an equal volume of culture medium containing 10% FBS and centrifuged at ∼300× *g* for 5 minutes. The resulting pellet was resuspended in fibroblast basal medium (in 500 ml) (Cat. #CC3131, Lonza Group Ltd.). The isolated atrial fibroblasts were seeded in 10-mm culture dishes at 30% confluence and maintained at 37 °C in an incubator with 95%O_2_+5%CO_2_ and were confirmed by positive immunofluorescence for Vimentin (a fibroblast marker) and negative staining for Desmin (an endothelial marker). Fibroblasts reached approximately 75% confluence within 5 to 7 days after plating and were used for experiments between passages 4 and 6.

### Adenoviral Delivery or Knockdown of *Sorbs2* Gene in Atrial Fibroblasts

Silencing of *Sorbs2* gene in WT atrial fibroblasts was achieved by transduction of adenoviruses carrying mouse *Sorbs2*-shRNA (Ad-shRNA). Adenoviruses containing scrambled RNAi sequence (Ad-scramble-RNAi) were used as controls. For overexpression studies, cells were transduced with adenoviruses encoding the mouse *Sorbs2* gene (Ad-Sorbs2), while adenoviruses carrying the CMV promoter (Ad-CMV) served as controls. All adenoviruses were purchased from Vector Biolabs Inc. and used at a multiplicity of infection (MOI) of 50.^25^

### Scratch-Wound Assay

Atrial fibroblasts were seeded at a density of 1×10^5^ cells/well in 6-well plates and allowed to attach for 24 h. Prior to treatment or analysis, cells were serum-starved in FBS-free medium for 24 h. A single linear scratch (0.6 cm) was made across the cell layer using a sterile 200-µl pipette tip. Reference marks were drawn on the underside of the plates to document that no cells remained in the scratched area and to allow repeated imaging of the same regions during follow-up. Cell migration into the scratched area was monitored after 24 h, and the extent of wound closure was quantified using ImageJ software. For each image, the open wound area was measured as the cross-sectional area between the wound edges. The percentage of wound closure was then calculated as: Wound closure (%) = A_0_ - A_t_ /A_0_×100.^26^

### Transwell Migration Assay

The evaluation of cell migration was conducted using a colorimetric assay in 24-well plates fitted with polycarbonate membrane inserts (8-µm pore size) (Colorimetrix Inc.). Atrial fibroblasts were suspended in serum-free medium and seeded in the upper chamber at a concentration of 1×10^6^ cells/ml. After 24 h of incubation, non-migrated cells remaining on the upper surface were gently removed with a cotton swab. Cells that traversed to the underside of the membrane were rinsed with PBS, fixed in 4% neutral buffered formaldehyde, and stained with 0.25% crystal violet for 15 min. Excess dye was washed off with sterile water, and membranes were air-dried before mounting. Migrated cells were counted in five randomly selected microscopic fields per insert at 200x magnification.

### Western Blotting

Protein expression was determined by immunoblotting as previously described.^19,20^ Primary antibodies used for this study were listed as follows: mouse monoclonal anti-Sorbs2 (1:1000, Cat. #SAB4200183, MilliporeSigma Corp.), rabbit polyclonal anti-Col I (1:500, Cat. #14695-1-AP, Proteintech Group Inc.), mouse monoclonal anti-Col III (1:500, Cat. #C7805, MilliporeSigma Corp.), rabbit polyclonal anti-TGFβ1 (1:1000, Cat. #2198-1-AP, Proteintech Group Inc.), rabbit polyclonal anti-α-SMA (1:1000, Cat. #ab5694, Abcam Ltd.), rabbit polyclonal anti-phospho-STAT3 (Tyr 705) (1:1000, Cat. #P40763, Cell Signaling Technology Inc.), mouse monoclonal anti-Periostin (1:500, Cat. #66491-1-Ig, Proteintech Group Inc.), mouse monoclonal anti-Desmoglein-2 (Cat. #61002, Progen Biotechnik GmbH, Germany), rabbit polyclonal anti-Cx43 (1:1000, Cat. #3512, Cell Signaling Technology, Inc.), rabbit polyclonal anti-Cx40 (1:1000, Cat. #ab313644, Abcam Inc.), rabbit polyclonal anti-MMP1 (1:500, Cat. #10371-2-AP, Proteintech Group Inc.), rabbit polyclonal anti-MMP3 (1:500, Cat. #66338-1-lg, Proteintech Group Inc.), rabbit polyclonal anti-TIMP1 (1:500, Cat. #30869-1-AP, Proteintech Group Inc.), rabbit polyclonal anti-TIMP3 (1:500, Cat no. 10858-1-AP, Proteintech Group Inc.), and GAPDH (1:5000, Cat. #10494-1-AP, Proteintech Group Inc.) antibodies. Optical density of the bands was analyzed with Scion Image software and quantified with ImageJ software. Densitometric band intensities were normalized to GAPDH as a loading control.

### Enzyme-Linked Immunosorbent Assay (ELISA)

Concentrations of interleukin 6 (IL-6) were determined using commercial ELISA kits (Cat. #KE00007, Proteintech Group Inc.) in accordance with the manufacturer’s instructions. Briefly, fibroblast-culture supernatants or serum samples were collected after centrifugation at 5x *g* for 5 minutes. Standards and 1:16 diluted samples (100 μl per well) were added in triplicate to 96-well plates pre-coated with a capture antibody and then incubated following the manufacturer’s instructions. After four washes with wash buffer (350-400 μl per well), the plates were sequentially incubated with detection antibodies followed by HRP-conjugated secondary antibodies. The signal was developed using TMB (3,3’,5,5’-tetramethylbenzidine) substrate and stopped with an acidic stop solution. IL-6 concentrations were determined from standard curves generated by a four-parameter logistic regression model and adjusted for sample dilutions.

### RNA Immunoprecipitation (RIP), Next-Generation RNA-Sequencing, and Bioinformatics Analysis

RNA immunoprecipitation and the next-generation RNA-sequencing analysis were conducted as we have reported.^25^ Briefly, mouse anti-Sorbs2 antibodies (2 ug, MilliporeSigma Corp.) and magnetic beads (50 ul) were added in the cell lysates of whole heart and then incubated overnight at 4 °C with gentle rotation. Extracted RNAs from the ribonucleoprotein complexes (0.2 µg) of anti-Sorbs2 antibodies were collected for the next-generation RNA-sequencing followed by bioinformatics analysis at the Molecular Biology Core Facility of Mayo Clinic in Rochester (MN, USA). Gene expression is expressed by Reads Per Kilobase of transcript per Million reads mapped (RPKM).

### Chemicals

All chemicals, unless stated otherwise, were purchased from Sigma-Aldrich Corp.

### Statistical Analysis

Unless otherwise indicated, results are expressed as mean ± standard error (SE). For normally distributed data, Student’s t-test with Welch’s correction was applied to compare the data between two groups. One-way ANOVA with Holm’s post-hoc test was employed to assess differences among groups. For non-normally distributed data or sample sizes fewer than six, the Mann-Whitney U test was used for comparisons between two groups. The significance of associations between categorical variables was assessed using Fisher’s exact test. *P*-value less than 0.05 was considered statistically significant. Statistical analysis was performed using GraphPad Prism v11 (GraphPad Software Inc.).

For RNA-sequencing analysis, differential gene expressions were determined using a combination of tools, and *P* values were adjusted for multiple testing using the Benjamini-Hochberg false discovery rate (FDR) correction method. Genes with an FDR < 0.05 and a log fold change (logFC) ≥ ±1 are considered statistically significant.^20^

## RESULTS

### Electrical Abnormalities in the Atria of *Sorbs2* KO Mice

*Sorbs2* KO mice progressively developed intra-atrial conduction delay and spontaneous atrial arrhythmias. Representative ECG recordings from a 4-month-old *Sorbs2* KO mouse demonstrate double-humped P waves (Figure 1A) and spontaneous AF (Figure 1B). In contrast, such ECG abnormalities were not observed in WT control mice.

**Figure 1.**
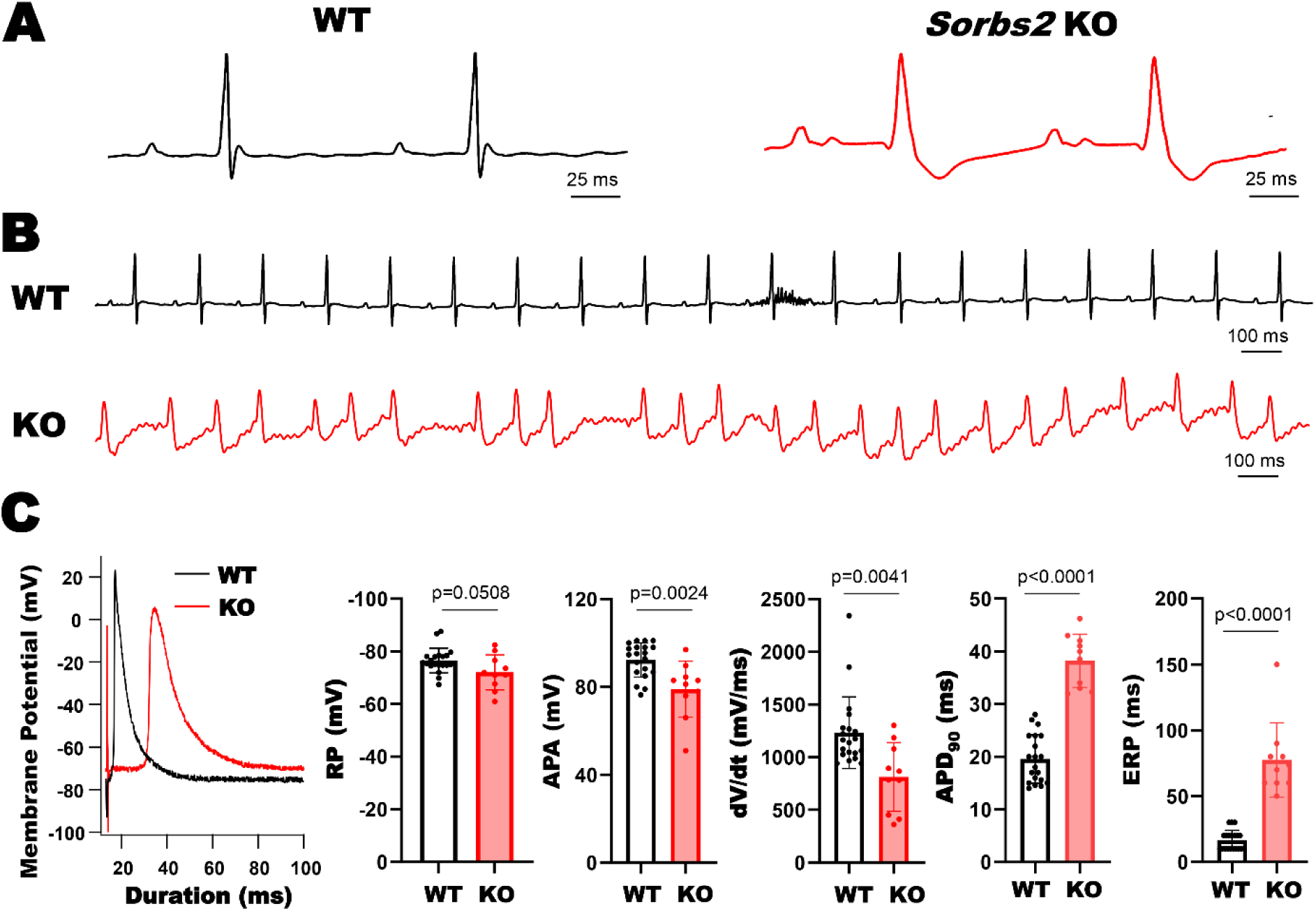
Atrial electrical remodeling in *Sorbs2* KO mice at 4 months of age. **A:** Representative surface ECGs were recorded from a WT mouse (left panel) and a *Sorbs2* KO mouse (right panel) at 4 months of age. The *Sorbs2* KO mouse progressively developed bifid P wave and right bundle branch block. **B:** Surface ECG recordings from a 4-month-old WT mouse show normal sinus rhythm (upper panel), whereas those from an age-matched *Sorbs2* KO mouse demonstrate spontaneous atrial fibrillation, characterized by the absence of organized P waves, disorganized atrial electrical activity, and irregular R-R intervals (lower panel). **C:** Action potentials (APs) were elicited from atrial endomyocardial free walls from WT and *Sorbs2* KO mice at 4 months of age by electrical stimuli via bipolar electrodes at 200-ms pacing cycle length. *Sorbs2* KO mice displayed delayed excitation to electrical impulse, reduced action potential amplitude (APA) and upstroke velocity (dV/dt) at phase 0, and prolonged action potential durations at 90% repolarization (APD_90_) and the effective refectory period (ERP), without altering the resting potential (RP). Grouped results obtained from WT mice (n=20) and *Sorbs2* KO mice (n=10) with individual data points and statistical significance are shown in bar graphs (Statistical comparisons between WT and KO mice were conducted using Student’s *t*-test).

APs recorded from atrial endocardial free walls of *Sorbs2* KO mice exhibited delayed excitation to electrical impulse, reduced AP amplitude (92.89±1.94 mV in WT, n=20, vs. 79.04±4.28 mV in KO, n=10, p<0.05) with slowed upstroke velocity at phase 0 (1231.51±76.02 mV/ms in WT, n=20, vs. 802.05±108.78 mV/ms in KO, n=10, p<0.05), and prolongation of APD_90_ (19.59±1.03 ms in WT, n=20, vs. 38.17±1.70 ms in KO, n=10, p<0.05) and ERP (16.50±1.66 ms in WT, n=20, vs. 77.40±8.92 ms in KO, n=10, p<0.05) without significantly changing the resting membrane potential (−76.55±1.05 mV in WT, n=20, vs. −72.04±2.22 mV in KO, n=10, p=N.S.) (Figure 1C).

### Atrial Fibrosis and Enlargement in *Sorbs2* KO Mice

Progressive atrial fibrosis is a hallmark of structural remodeling in *Sorbs2* KO mice. We measured the amount of fibrosis by Masson’s trichrome staining of the *Sorbs2* KO and WT atria. *Sorbs2* KO mice displayed significant atrial enlargement and increased fibrosis at 4-5 months of age, compared to age-matched WT controls. Representative Masson’s trichrome-stained sections of LA from WT and *Sorbs2* KO mice are shown in Figure 2A, illustrating a remarkable increase in atrial fibrosis and thrombus formation in *Sorbs2* KO mouse. The total atrial fibrotic area was quantified by summation of continuous serial sections (Figure 2B). There was significantly more fibrosis in the atria of *Sorbs2* KO mice compared to WT mice. No difference was found in the percentage of fibrosis between the LA and RA of *Sorbs2* KO mice. These results indicate that loss of Sorbs2 results in profound structural remodeling and fibrosis formation in the atria.

**Figure 2.**
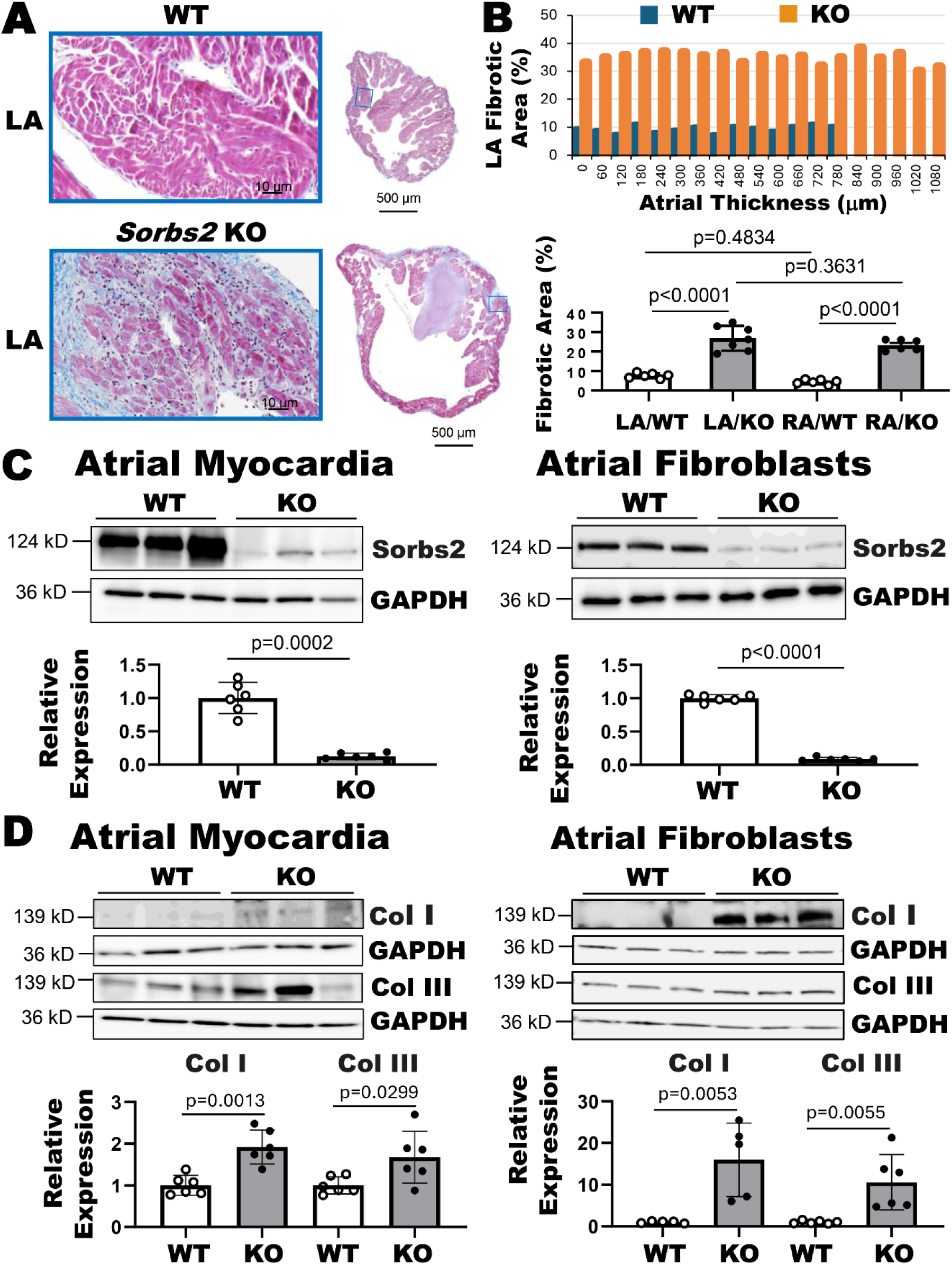
Atrial structural remodeling in *Sorbs2* KO mice at 4 months of age. **A**: Representative Masson’s trichrome staining of left atrial sections from WT and Sorbs2 KO mice, with boxed areas highlighting magnified regions of the full sections. **B**: Quantitative analysis of fibrotic area in the left (LA) and right atria (RA) of WT and *Sorbs2* KO mice demonstrates a significant increase in fibrosis and thrombus formation in *Sorbs2* KO mice. Similar results were observed in the right atria (RA). No difference was found in the percentage of fibrosis between the LA and RA of *Sorbs2* KO mice (Differences across RA and LA groups in WT and KO mice were evaluated by one-way ANOVA with Holm’s correction for multiple comparisons). **C:** Protein expression of Sorbs2 was markedly decreased in both atrial myocardia and atrial fibroblasts of *Sorbs2* KO mice, compared to WT controls (n=6 mice of each group, statistical significance between WT and KO mice was determined using Student’s *t*-test with Welch’s correction). **D:** Col I and Col III protein levels were significantly increased in the atrial myocardia and atrial fibroblasts of *Sorbs2* KO mice. Grouped results with individual data points and statistical significance are shown in bar graphs (n=5-6 mice of each group). Comparisons of Sorbs2, Col I, and Col III levels between WT and KO myocardium and fibroblasts were performed using Student’s *t*-test with Welch’s correction, and Col I expression in fibroblasts was compared using the Mann-Whitney U test.

We measure the protein levels of Col I and Col III in the atrial myocardia and atrial fibroblasts from *Sorbs2* KO mice. Sorbs2 protein levels were markedly reduced by 80-90% (Figure 2C) in both myocardia and fibroblasts isolated from *Sorbs2* KO atria. Moreover, expression levels of Col I and Col III were significantly increased in *Sorbs2* KO mice by 1.8-fold and 1.7-fold in isolated atria and by 16.0-fold and 11.7-fold in fibroblast cultures, respectively, compared to those from WT controls (Figure 2D).

### Impaired Migratory Capacity of Atrial Fibroblasts from *Sorbs2* KO Mice

Since cardiac fibroblasts play a central role in the development of cardiac fibrosis and structural remodeling, we further assessed the role of Sorbs2 in fibroblast function using atrial fibroblasts isolated from *Sorbs2* KO mice and WT controls. In the Transwell migration assay, the fibroblasts from *Sorbs2* KO mice exhibited markedly reduced migratory capacity compared with WT cells (migrated cell number: 302.5±27.5 vs. 1134.0±38.5, n=6 per group; p<0.05) (Figure 3A). Similar observation was noted in the scratch-wound assay, *Sorbs2* KO fibroblasts displayed significantly delayed wound-healing closure compared to WT fibroblasts (migration area at 24 h: 18.5±3.8% vs. 70.1±6.7%, n=6 biological replicates; p<0.05) (Figure 3B). Furthermore, a 2.10-fold increase of Sorbs2 expression in *Sorbs2* KO fibroblasts 48 h transduction with Ad-Sorbs2 (50 MOI) restored its wound-healing capacity to that of WT fibroblasts, compared to cells transduced with Ad-CMV promoter (50 MOI). These findings demonstrate that Sorbs2 is required for normal fibroblast motility and loss Sorbs2 leads to impaired fibroblast migration. Grouped results with statistical analyses are presented in bar graphs.

**Figure 3.**
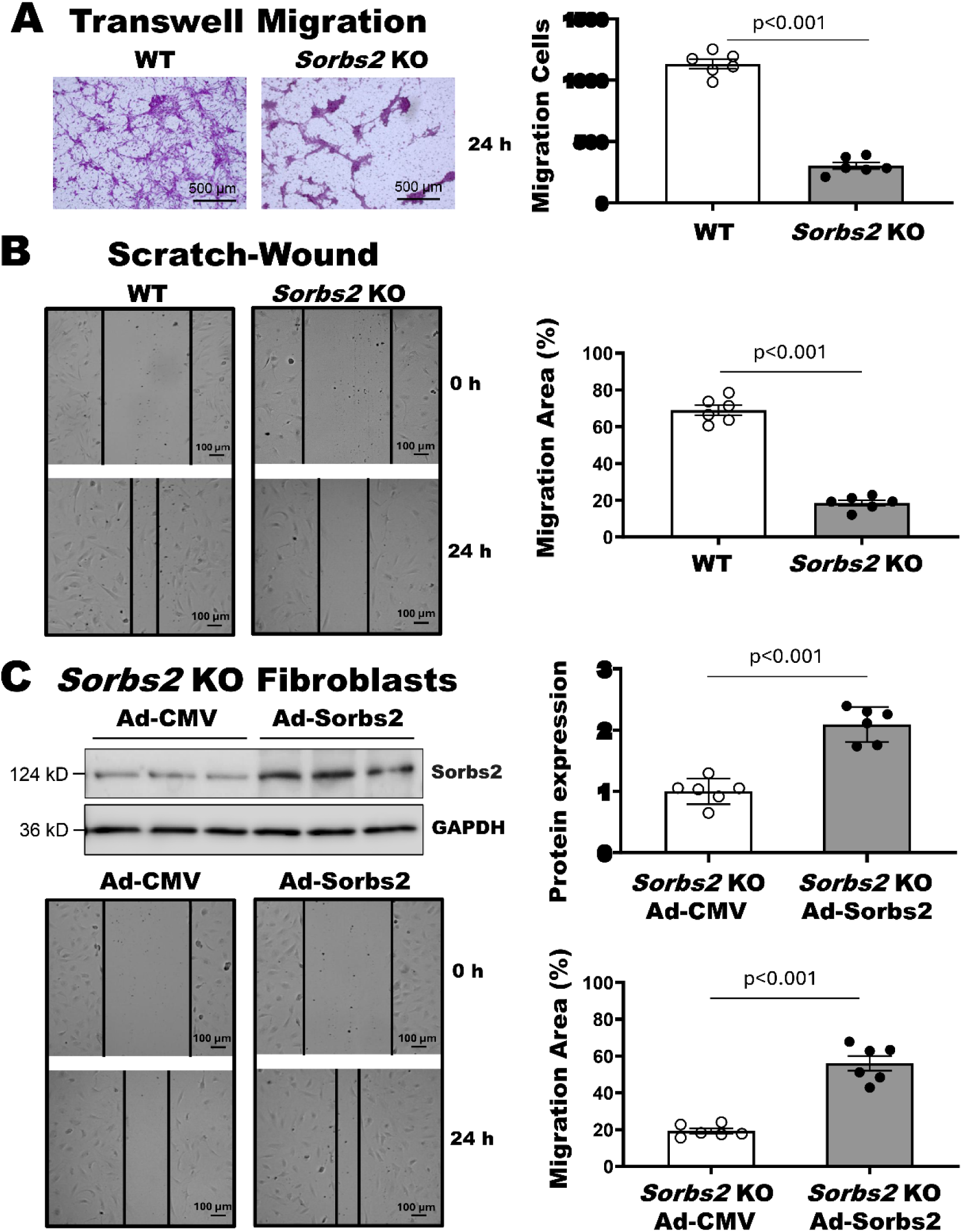
Functional impairment of atrial fibroblasts isolated from *Sorbs2* KO mice. **A:** Representative images of Transwell migration (**A**) and scratch-wound assays (**B**) of atrial fibroblasts isolated from WT and *Sorbs2* KO mice. A significant reduction in migration capacity was observed in atrial fibroblasts from *Sorbs2* KO mice compared with WT controls (n=6 biological replicates, data from WT and KO fibroblasts were compared using Student’s *t*-test with Welch’s correction). **C:** Sorbs2 expression is increased by 2.1 folds in *Sorbs2* KO fibroblasts 48 h after transduction with Ad-Sorbs2 (50 MOI), compared to cells transduced with Ad-CMV promoter (50 MOI). Scratch-wound assays demonstrate that adenoviral delivery of *Sorbs2* restores the migration capacity of atrial fibroblasts derived from *Sorbs2* KO mice. Group data with statistical analyses are presented in bar graphs (n=6 biological replicates, data between two groups were compared using Student’s *t*-test with Welch’s correction).

### Downregulated Protein Expression of TGF-β1 Signaling in the Atria of *Sorbs2* KO Mice

To elucidate the mechanisms underlying atrial fibrosis in *Sorbs2* KO mice, we investigated the canonical profibrotic pathway by assessing the protein expression of TGF-β1 in both atrial myocardium and isolated atrial fibroblasts from *Sorbs2* KO mice. Significantly downregulated expressions of TGF-β1 were observed in the atrial myocardia (Figure 4A) and isolated atrial fibroblasts (Figure 4B) from *Sorbs2* KO mice. Moreover, the downregulation of α-smooth actin (α-SMA) and periostin, markers of myofibroblasts, further suggest lack of myofibroblast differentiation in fibroblasts from *Sorbs2* KO mice. Hence, these findings suggest that atrial fibrosis in *Sorbs2* KO mice is not mediated through the canonical TGF-β1-dependent signaling pathways or myofibroblast transformation.

**Figure 4.**
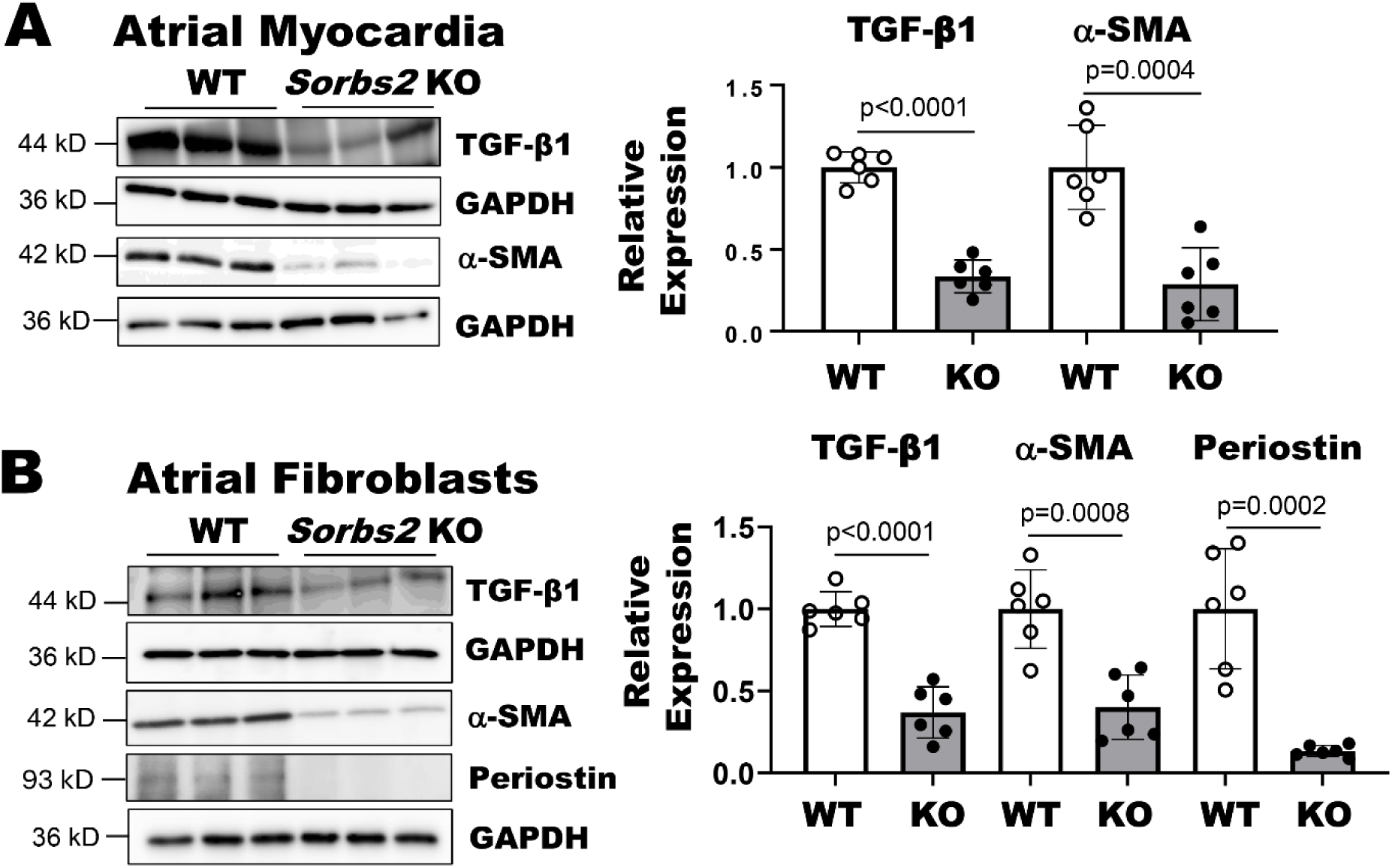
Downregulation of TGF-β1 signaling in the atria of *Sorbs2* KO mice. Protein expression levels of TGF-β1 and α-SMA were downregulated in the atrial myocardia (**A**) and atrial fibroblasts (**B**) from *Sorbs2* KO mice in comparison to those of WT mice. In addition, expression of periostin, a characteristic marker of myofibroblasts, was markedly reduced in atrial fibroblasts from *Sorbs2* KO mice, indicating attenuated fibroblast-to-myofibroblast differentiation. Grouped results with individual data points and statistical significance are illustrated in bar graphs (n=6 mice for both groups, statistical significance between WT and KO mice was assessed using Student’s *t*-test with Welch’s correction).

### Reduced Expression of Cx40, Cx43, and Desmoglein-2 (DSG2) and Increased Phosphorylation Levels of STAT3 (Tyr705) in the Atria of *Sorbs2* KO Mice

Cx40, Cx43, and DSG2 are key components of intercellular junctions that contribute to electrical conduction, cell-cell communication, and mechanical adhesion in the myocardium. In *Sorbs2* KO atria, the expression levels of *Gja1*, *Gja5*, and *Dsg2* were significantly reduced, accompanied by corresponding decreases of 79.28%, 36.0%, and 73.78%, respectively, in protein levels (Figure 5A and 5B).

**Figure 5.**
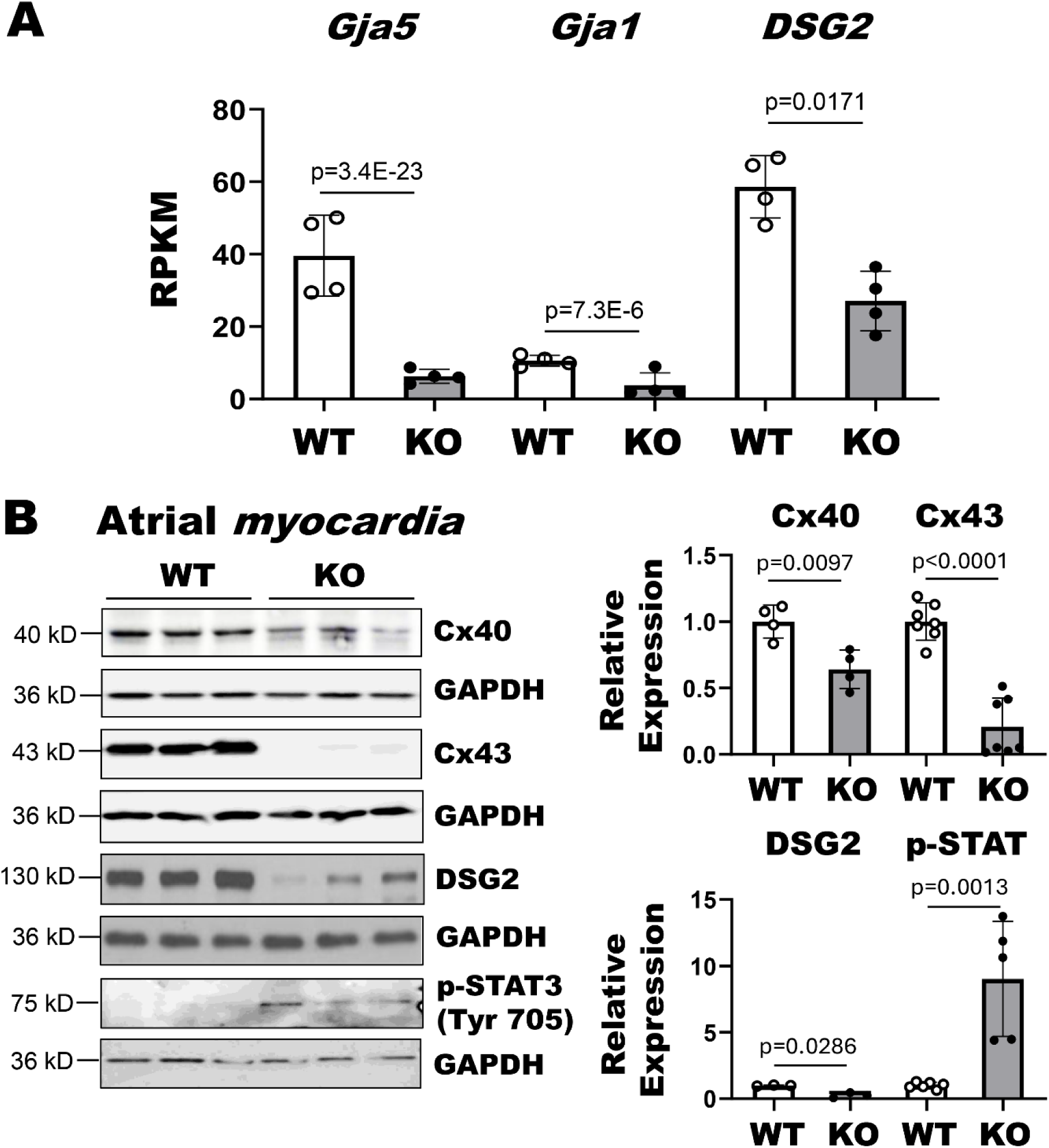
Reduced expression of Cx43, Cx40, and DSG2, accompanied by enhanced STAT3 phosphorylation at tyrosine 705 (Tyr705) in the atria of *Sorbs2* KO mice. **A:** Gene expression of *Gja5* (FDR=3.38E^−20^ and logFC= −2.77), *Gja1* (FDR=0.0001 and logFC= −1.21), and *DSG2* (FDR=0.040 and logFC= −1.43) were significantly downregulated in the myocardia of Sorbs2 KO mice. Gene expression levels were expressed as reads per kilobase of transcript per million mapped reads (RPKM) and analyzed using GATK, HaplotypeCaller, and RVBoost software, with P values adjusted for multiple testing using the Benjamini-Hochberg false discovery rate (FDR) method. **B:** Correspondently, the protein expression of Cx40, Cx43, and DSG2 was significantly reduced by 36.0%, 79.28%, and 73.78%, respectively, while that of p-STAT3 (Tyr705) was enhanced in the atria of *Sorbs2* KO mice compared with WT controls. Comparisons of Cx40, DSG2, and p-STAT protein levels between WT and KO mice (n=6-7 mice) were conducted using the Mann-Whitney U test, and Cx43 levels (n=3 mice) were compared using Student’s *t*-test.

We further examined the activation of STAT3 signaling pathway by assessing STAT3 phosphorylation at tyrosine 705 (Tyr705), a well-established marker of STAT3 signaling activation.^27^ In *Sorbs2* KO atria, p-STAT3 (Tyr705) levels were markedly increased in atria (1.0±0.10 in WT vs. 9.02±1.77 in KO, n=5-6 mice, p<0.05) (Figure 5B). These findings suggest that impaired cell-cell communication and mechanotransduction may contribute to activation of the STAT3 signaling pathway.

### Increased Interleukin-6 (IL-6) Secretion in the Atrial Fibroblasts from *Sorbs2* KO Mice

IL-6 is an upstream cytokine that activates the STAT3 signaling pathway and it is produced mainly by cardiac fibroblasts. We compared the IL-6 secretion in atrial fibroblasts isolated from WT and *Sorbs2* KO mice. *Sorbs2* KO mice secreted significantly higher levels of IL-6 under baseline conditions (3.30±0.46 ng/mL in KO vs. 2.07±0.73 ng/mL in WT; n=6, p<0.05) and after a 24-h incubation with 1 μg/ml lipopolysaccharide (LPS) (7.79±0.60 ng/mL in KO vs. 5.59±0.76 ng/mL in WT; n=6, p<0.05) (Figure 6A). A similar increase was observed in atrial fibroblasts from WT mice following *Sorbs2* knockdown via shRNA transduction, compared with cells transduced with Ad-Scramble-RNAi. Under baseline conditions, Sorbs2-silenced fibroblasts exhibited higher levels of IL-6 production (1.73±0.14 ng/mL) than controls (1.08±0.04 ng/mL; n=6, p<0.05), and this difference was further enhanced by LPS stimulation (9.28±0.26 ng/mL with Ad-Sorbs2 shRNA vs. 7.64±0.09 ng/mL with Ad-scramble-RNAi; n=6, p<0.05) (Figure 6B). Additionally, next-generation sequencing revealed that the expression of *IL6Rα* gene, which encodes the IL-6 receptor α-subunit, was approximately threefold higher in *Sorbs2* KO mouse hearts, whereas the expression of *IL6ST* gene, which encodes glycoprotein 130 (gp130, a component of the IL-6 receptor complex), remained unchanged compared with WT controls (Figure 6C). These findings indicate enhanced IL-6 signaling under conditions of Sorbs2 deficiency.

**Figure 6.**
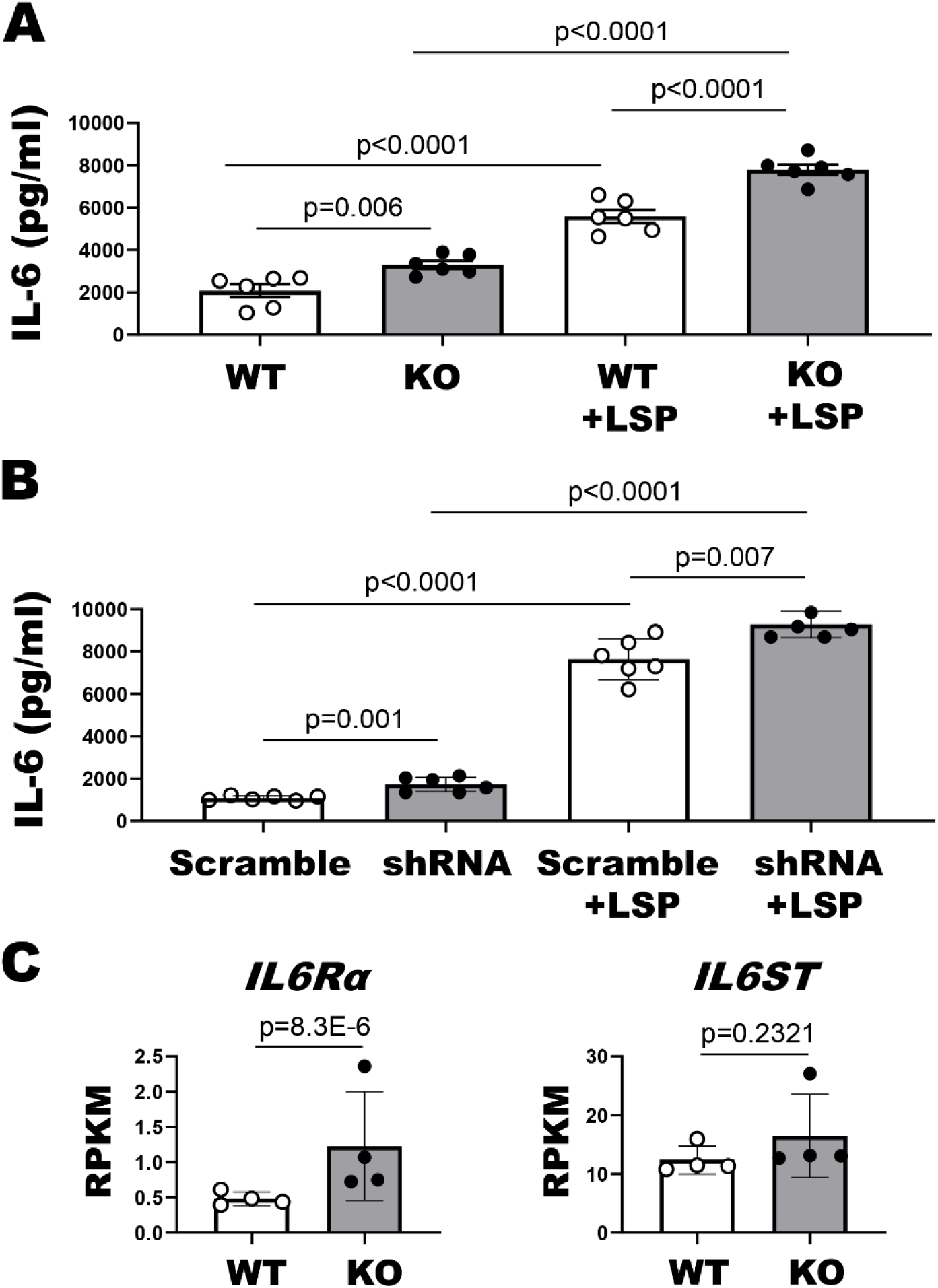
Enhancement of IL-6 receptor gene expression and IL-6 secretion in atrial fibroblasts isolated form *Sorbs2* KO mice. **A:** There is a significant increase in IL-6 secretion in atrial fibroblasts isolated from *Sorbs2* KO mice at baseline and 24 h after incubation with 1 μg/ml Lipopolysaccharide (LPS), compared to WT mice (n=6 biological repeats for each group, group differences were assessed using one-way ANOVA with Holm’s post hoc test for multiple comparisons. **B:** Similar results were observed in atrial fibroblasts isolated from WT mice 48 h after silencing *Sorbs2* using Ad-shRNA (50 MOI) with and without LPS stimulation. Transduction with Ad-scramble-RNAi (50 MOI) served as a control. Group data with statistical analysis are illustrated in bar graphs (n=6 biological repeats for each group, differences among groups were evaluated using one-way ANOVA with Holm’s post hoc test). **C:** RNA expression levels of the *IL6Rα* gene (encoding the IL-6 receptor α-subunit) and the *IL6ST* gene (encoding glycoprotein 130 or gp130, a component of the IL-6 receptor complex) were measured in *Sorbs2* KO mouse hearts using next-generation RNA sequencing. *IL6Rα* expression (FDR=0.006 and logFC=1.213) was significantly increased in *Sorbs2* KO mice compared with WT controls, whereas *IL6ST* expression (FDR=0.412 and logFC=0.304) showed no significant difference (n=4 mice). Gene expression levels were expressed as RPKM and analyzed using GATK, HaplotypeCaller, and RVBoost software, with P values adjusted for multiple testing using the Benjamini-Hochberg false discovery rate (FDR) method. Genes with an FDR ≤ 0.05 and a logFC ≥ 1 are considered upregulated. refers to reads per kilobase of transcript per million mapped reads.

### Imbalanced MMP/TIMP Expression in the Atrial Fibroblasts of *Sorbs2* KO Mice

*MMP* and *TIMP* are also the downstream genes of STAT3 signaling. There were significant increases in *MMP1, MMP3, TIMP1 and TIMP3* gene expressions, but not *TIMP2* expressions, in *Sorbs2* KO mouse hearts (Figure 7A). However, examination of protein levels showed a significant downregulation of MMP-1 and MMP-3 (n=6, p<0.05), accompanied by increased TIMP-1 expression (n=6, p<0.05) in both *Sorbs2* KO atrial myocardia and cultured atrial fibroblasts, while TIMP-3 levels remained unchanged (Figure 7B and 7C). Despite increased expression of *MMP1* and *MMP3* genes, the downregulation of their protein levels may reflect enhanced protein degradation as a protective response. Such protein expression profiles indicate an imbalance between MMPs and TIMPs, leading to ECM protein accumulation in *Sorbs2* KO mouse atria.

**Figure 7.**
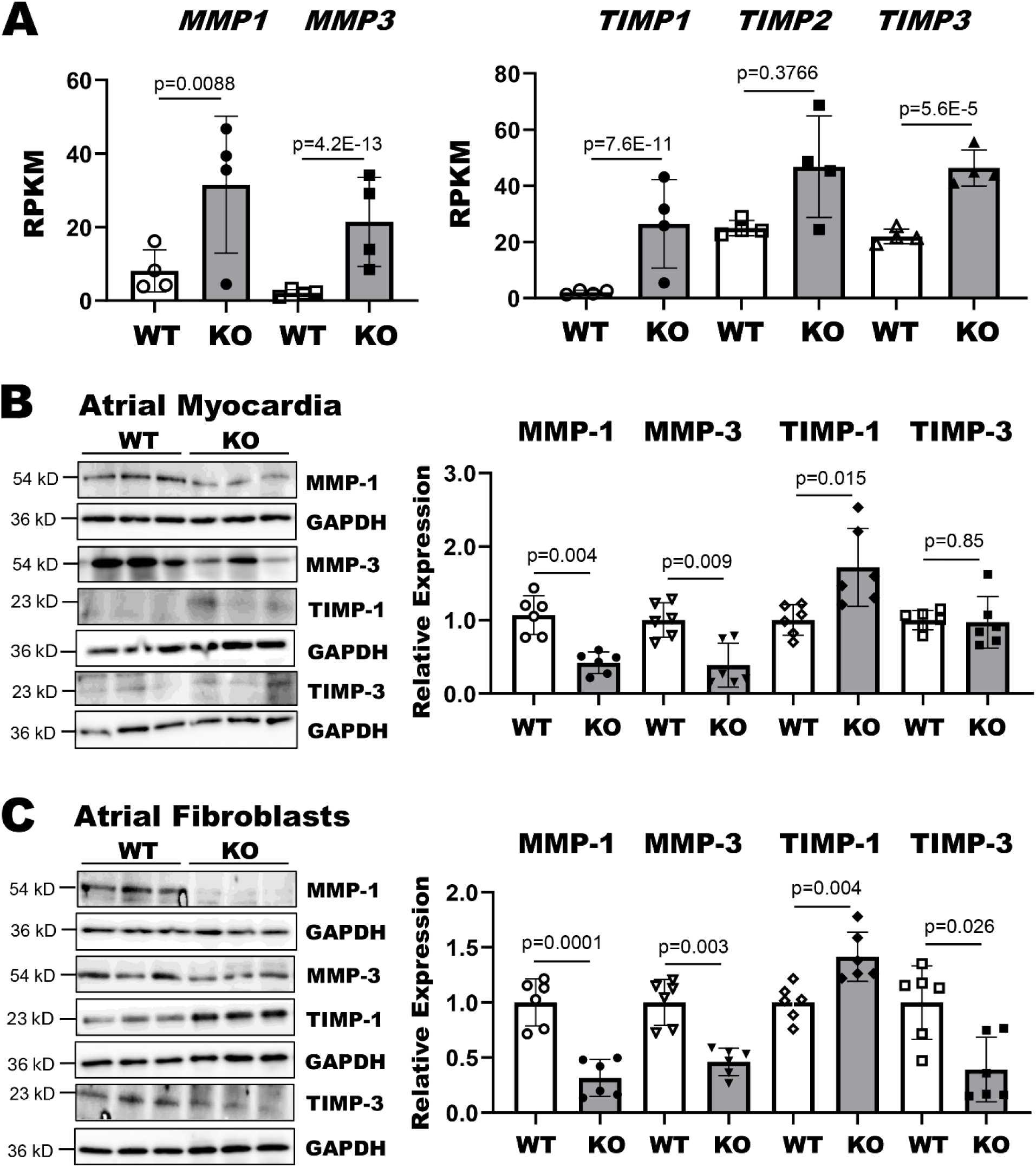
Imbalance in MMP and TIMP expression in the atria of *Sorbs2* KO mice. **A:** Next-generation sequencing revealed increased expression of *MMP1* (FDR=0.036, logFC=1.77), *MMP3* (FDR=6.35×10^−11^, logFC=3.23), *TIMP1* (FDR=6.47×10^−9^, logFC=3.48), and *TIMP3* (FDR=6.0×10^−4^, logFC=1.02), whereas *TIMP2* showed no significant change (FDR=0.018, logFC=0.77) in *Sorbs2* KO mouse hearts (n=4 mice). Gene expression levels were expressed as RPKM and P values were adjusted for multiple testing using the Benjamini-Hochberg false discovery rate (FDR) correction method. Genes with an FDR) ≤ 0.05 and a logFC ≥ 1 are defined as upregulated. **B:** However, protein levels of MMP-1 and MMP-3 were significantly reduced, accompanied by increased TIMP-1 expression and unchanged TIMP-3 levels in atria of Sorbs2 KO mice, suggesting accelerated turnover of MMP-1 and MMP-3 proteins in *Sorbs2* KO mice despite increased gene expression. Group data with statistical analysis are presented in bar graphs (n=6 mice for each group; difference between WT and KO mice was evaluated using Student’s t-test with Welch’s correction). **C:** A similar pattern was observed in atrial fibroblasts, except for a reduction in TIMP3 expression. This protein expression profile indicates an imbalance in the MMP/TIMP system in *Sorbs2* KO mouse atria. Group data with statistical analysis are presented in bar graphs (n=6 mice for each group; difference between WT and KO mice was evaluated using Student’s t-test with Welch’s correction).

### Decrease Sorbs2 expression in the atrial appendages from patients with DM

A total of 68 patients were included in the study, comprising 38 non-diabetic subjects and 32 diabetic patients (6 with type 1 diabetes and 26 with type 2 diabetes). No significant differences were observed between the two groups regarding age, sex, blood pressure, cardiac and renal function, and the prevalence of hypertension, cardiomyopathy, valvular disease, arrhythmias, persistent or paroxysmal AF, and obstructive sleep apnea syndrome despite elevated fasting blood glucose levels and body mass index in diabetic patients (Table S1). Importantly, atrial Sorbs2 protein expression was significantly reduced in diabetic patients, especially among those with AF, compared with non-diabetic subjects (Figure 8).

**Figure 8:**
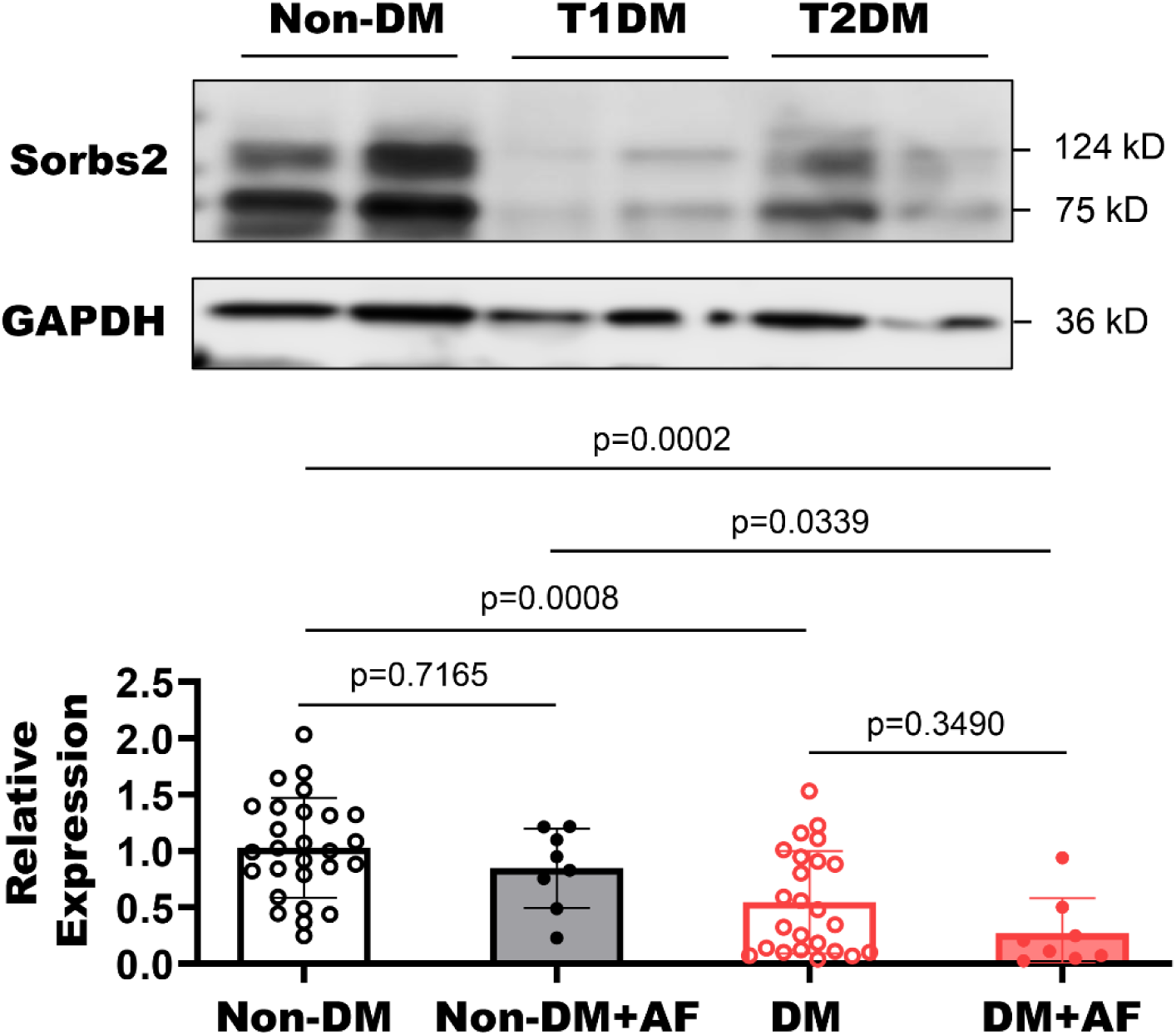
Downregulation of Sorbs2 expression in the atrial appendages of diabetic patients. Representative Western blots show two major Sorbs2 protein bands (∼75 kDa and ∼124 kDa) in human atrial tissues. Quantitative analysis demonstrates statistically significantly lower expression of both Sorbs2 isoforms in patients with type 1 (T1DM) and type 2 diabetes mellitus (T2DM) than in non-diabetic subjects. Group differences were assessed using one-way ANOVA with Holm’s post hoc test for multiple comparisons.

## DISCUSSION

This study demonstrates, for the first time, that loss of Sorbs2 recapitulates the hallmark features of atrial cardiomyopathy, as evidenced by the following findings. First, *Sorbs2* KO mice developed severe atrial enlargement, extensive fibrosis, thrombus formation, conduction delay, and spontaneous AF. Second, *Sorbs2* KO atria exhibited reduced Cx40/43 and DSG2 expression, potentially disrupting the organization of intercellular adhesion complexes and gap junctions and promoting mechano-electrical uncoupling. Third, atrial fibroblasts from *Sorbs2* KO mice had impaired migratory and wound-healing capacities, accompanied by increased IL-6 production, suggesting a dysfunctional hypersecretory fibroblast phenotype. Fourth, activation of IL-6/STAT3 inflammatory pathway, rather than the canonical TGF-β1/Smad pathway, appears to play a critical role in *Sorbs2* deficiency-induced atrial fibrosis. Fifth, loss of Sorbs2 was associated with increased expression of Col I and Col III, together with downregulation of MMP-1 and MMP-3 and upregulation of TIMP-1 and TIMP-3 in atrial tissues, thereby favoring ECM accumulation. Importantly, atrial Sorbs2 expression was significantly decreased in diabetic patients, particularly among those with AF.

### Loss of Sorbs2 Links Intercellular Junction Dysfunction to Profibrotic Signaling

The structural and functional integrity of ICDs and Z-discs depends on coordinated interactions among adhesion molecules, ion channels, and adaptor proteins. DSG2 provides mechanical adhesion and preserves tissue integrity under mechanical stress, whereas Cx40 and Cx43 form gap junctions that mediate intercellular electrical coupling throughout the myocardium.^28–30^ Sorbs2 encodes a cytoskeletal adaptor protein that predominantly localizes to cardiomyocyte ICDs and Z-discs, where it stabilizes and organizes these adhesion complexes and gap junctions.^18^ We previously reported that *Gja1*, *Gja5,* and *DSG2* are enriched in ribonucleoprotein complexes immunoprecipitated with anti-Sorbs2 antibodies from mouse hearts, suggesting that Sorbs2 may also function as an RNA-binding protein to regulate Cx and DSG2 expression.^18,25^ Dysfunction of DSG2 or Cx43 has been reported to promote myocardial interstitial fibrosis.^28,31,32^ Indeed, disruption of cardiomyocyte-fibroblast communication and mechanoelectrical coupling can activate inflammatory and profibrotic signaling pathways, thereby contributing to the development of cardiac fibrosis.^33–35^ Consistent with these findings, we demonstrated that the expression of Cx40/43 and DSG2 was markedly downregulated in *Sorbs2* KO atria. Given the established role of Sorbs2 in cytoskeletal organization and mechanotransduction, loss of Sorbs2 may provide a mechanistic link between impaired cardiomyocyte-fibroblast communication, disruption of intercellular structural organization, and activation of profibrotic signaling in *Sorbs2* KO atria. However, future studies employing cell type-specific Sorbs2 deletion models and direct cell-cell communication analyses will be required to delineate the relative contributions of cardiomyocytes-fibroblast and fibroblast-fibroblast interactions to atrial remodeling.

### Sorbs2 Deficiency Promotes Atrial Fibrosis Independently of Canonical TGF-β1/Smad Signaling

Cardiac fibroblasts are among the most abundant nonmyocyte cell populations in the heart, accounting for approximately 60% of nonmyocytes in the healthy adult myocardium. In response to various pathological stimuli, including mechanical stress, inflammatory cytokines, and reactive oxygen species, cardiac fibroblasts can undergo activation and differentiation into myofibroblasts through multiple signaling pathways. Among these, the canonical TGF-β1/Smad pathway is considered one of the major profibrotic signaling mechanisms, regulating the expression of profibrotic genes, including those encoding Col I and α-SMA.^7^ Activated fibroblasts and myofibroblasts contribute to ECM deposition and remodeling, thereby providing structural support and mechanical integrity to the myocardium while also influencing intercellular mechanical and electrical coupling.^36^ In addition to regulating ECM homeostasis, cardiac fibroblasts secrete a variety of cytokines, chemokines, and growth factors, including TGF-β and IL-6, that modulate inflammatory responses and facilitate communication among cardiomyocytes, endothelial cells, and immune cells. Interestingly, despite the pronounced atrial cardiomyopathy and fibrosis observed in *Sorbs2* KO mice, we found reduced expression of TGF-β1 in both the atrial myocardium and cardiac fibroblasts, accompanied by decreased expression of the myofibroblast markers α-SMA and periostin. These findings suggest that the severe atrial fibrosis associated with *Sorbs2* deficiency is unlikely to be primarily driven by canonical TGF-β1/Smad-dependent fibroblast-to-myofibroblast transition.^37–40^

### Activation of IL-6/STAT3 Signaling Is Associated with Atrial Fibrosis under The Conditions of Sorbs2 Deficiency

JAK-mediated phosphorylation of STAT3 at Tyr705 is a well-established downstream event of cytokine and growth factor signaling activation, particularly in response to IL-6.^41,42^ Phosphorylated STAT3 translocates to the nucleus, where it regulates the transcription of genes involved in ECM protein synthesis and degradation, including *COL1A1*, *COL3A1*, *MMPs*, and *TIMPs*, as well as *IL6*, thereby establishing a positive feedback loop that can sustain IL-6 signaling.^8,43,44^ In the present study, we found that atrial fibrosis in *Sorbs2* KO mice was associated with activation of the IL-6/STAT3 signaling pathway. Consistent with this mechanism, atrial tissues from *Sorbs2* KO mice exhibited increased IL-6 expression and p-STAT3 (Tyr705) levels. These results suggest that activation of IL-6/STAT3 signaling may contribute to *Sorbs2* deficiency-associated atrial remodeling and fibrosis. This interpretation is consistent with previous studies demonstrating that IL-6/JAK/STAT3 signaling can promote cardiac fibrosis through mechanisms that are at least partly distinct from the canonical TGF-β/Smad pathway.^45^ Interestingly, increased STAT3 phosphorylation was detected in the atrial myocardium of *Sorbs2* KO mice but not in isolated cultured *Sorbs2*-deficient atrial fibroblasts. This difference suggests that STAT3 activation may depend on the broader myocardial microenvironment rather than being an intrinsic consequence of *Sorbs2* deficiency in fibroblasts alone. Given the complex interactions among cardiomyocytes, fibroblasts, endothelial cells, and immune cells within the atrial myocardium, these findings raise the possibility that coordinated intercellular signaling is required for the activation and amplification of the IL-6/STAT3 pathway *in vivo*.

### Imbalanced MMP/TIMP Expression Contributes to ECM Accumulation in Sorbs2-Deficient Atria

As the major source of ECM components, cardiac fibroblasts play a pivotal role in ECM remodeling, turnover, and maintenance of myocardial ECM homeostasis.^6^ Under physiological conditions, MMPs mediate the degradation and remodeling of interstitial collagens and other ECM components, whereas TIMPs constrain MMP activity to maintain an appropriate balance between ECM synthesis and degradation.^9,46^ Disruption of this balance can shift the myocardial environment toward impaired ECM degradation and excessive matrix accumulation. In *Sorbs2* KO mice, we observed a marked imbalance in MMP and TIMP protein expression in both atrial fibroblasts and atrial myocardium. Specifically, MMP-1 and MMP-3 protein levels were substantially reduced despite significant increases in *MMP1* and *MMP3* gene expression. This discrepancy may reflect post-transcriptional regulation or altered protein stability in *Sorbs2*-deficient myocardium and fibroblasts. In contrast, both gene and protein expressions of TIMP-1 and TIMP-3 were upregulated in *Sorbs2* deficient myocardia and fibroblasts. Such a misbalanced MMP/TIMP profile provides a potential explanation for the pronounced fibrosis observed in *Sorbs2* KO mice despite the absence of evidence for enhanced canonical TGF-β1/Smad-dependent fibroblast-to-myofibroblast transformation. The pathological importance of an altered MMP/TIMP balance in cardiac fibrosis, even in the absence of prominent myofibroblast transformation, is supported by previous studies. Interestingly, increased expression of endogenous MMP inhibitors, including TIMP-1 and the matricellular protein thrombospondin-1, has been reported in the hearts of *db/db* type 2 diabetic mice and has been associated with impaired ECM remodeling and cardiac fibrosis.^47,48^

### Loss of Sorbs2 Disrupts Fibroblast Migration and Promotes a Profibrotic Phenotype

Fibroblast migration is a critical component of the cardiac fibrotic response, as fibroblasts are recruited to sites of myocardial injury in response to inflammatory and profibrotic signals. Following recruitment, fibroblasts can become activated and differentiate into myofibroblasts, which promote ECM deposition and tissue remodeling. Notably, *Sorbs2*-deficient fibroblasts showed reduced migratory and wound-healing capacities, consistent with impaired fibroblast activation and function. Although diminished fibroblast migration may appear inconsistent with increased fibrosis, these processes can occur concurrently as results of dysregulated fibroblast function. Effective fibroblast-mediated ECM remodeling requires coordinated regulation of cell migration, adhesion, and matrix turnover; disruption of these processes may impair appropriate ECM homeostasis while favoring excessive ECM production and a profibrotic phenotype.^49–51^ In this study, we found that Sorbs2-deficient fibroblasts exhibit impaired migratory function and increased IL-6 production, suggesting a dysfunctional fibroblast phenotype characterized by enhanced inflammatory activity without differentiation into myofibroblasts. The precise mechanism underlying the impaired migratory capacity of Sorbs2-deficient fibroblasts remains unclear. However, as a scaffolding protein that links integrin-associated adhesion complexes to the actin cytoskeleton and participates in mechanotransduction, loss of Sorbs2 may disrupt cytoskeletal organization and mechanosensitive signaling, thereby compromising fibroblast migration while simultaneously promoting a dysregulated inflammatory and profibrotic phenotype.

### Sorbs2 Expression Influences Atrial Structural and Electrical Remodeling in DM

CREM-IbΔC-X transgenic mice and *LKB1* KO mice are two well-established models of atrial cardiomyopathy and AF.^52,53^ The arrhythmogenic phenotype in CREM-IbΔC-X mice is driven by ion-channel and Ca^2+^-handling abnormalities,^52^ whereas that in *LKB1* KO mice is primarily attributed to inflammatory and fibrotic remodeling with downregulated Cx expresions.^53^ We previously reported that loss of Sorbs2 impairs the expression and function of cardiac Nav1.5, Cav1.2, and Kv channels.^20^ In the present study, we further demonstrate that Sorbs2 deficiency promotes atrial fibrosis and AF through activation of IL-6/pSTAT inflammatory pathway and reduction of Cx and DSG2 expression.^20^ Hence, the observations from this study indicate that *Sorbs2* KO model recapitulates the key features of both CREM-IbΔC-X transgenic and *LKB1* KO models, integrating electrical remodeling with inflammatory and fibrotic atrial remodeling in the pathogenesis of AF.

Notably, atrial electrical remodeling in patients with persistent AF is characterized by shortening of APD and ERP,^54,55^ along with reportedly increased Sorbs2 expression.^56^ In contrast, prolonged APD has been consistently observed in DM in both experimental^57–59^ and clinical studies.^60^ Consistent with these findings, we observed markedly reduced atrial Sorbs2 expression in diabetic patients, particularly those with AF, suggesting that atrial Sorbs2 expression may contribute to the heterogeneity of atrial electrophysiological properties in patients with AF. Further large-scale studies investigating the relationship between Sorbs2 expression and atrial electrical heterogeneity may provide important mechanistic insights into atrial electrical remodeling and AF susceptibility across disease states.

## Authorship Contributions

T. Zou, X Xiong, and X. Sun performed experiments and analyzed data; BR. Stanga, RC. Daly, KL. Greason, JM. Stulak, PC. Tang, PJ. Spencer, PG. Rowse, JJ. Maleszewski, and Y. Cha enrolled patients and collected human atrial specimens; H. Lee and SJ. Asirvatham discussed results and edited the manuscript; T. Lu designed and performed experiments, analyzed data, and wrote the manuscript.

## Acknowledgements

We would like to thank Dr. Mrunal K. Dehankar, the Department of Biomedical Statistics and Informatics of Mayo Clinic, for help on the gene expression analysis. The Graphical Abstract was drawn using BioRender software (Science Suite Inc.).

## Abbreviations

Ad: adenovirus
AF: atrial fibrillation
AP: action potential
APA: action potential amplitude
APD_90_: action potential durations at 90% repolarization
α-SMA: α-smooth muscle actin
CABG: coronary artery bypass graft
Col I: collagen type I
Col III: collagen type III
Cx: connexin
DM: diabetes mellitus
DSG2: desmoglein-2
ECM: cardiac extracellular matrix
ELISA: enzyme-linked immunosorbent assay
EF: ejection fraction
eGFR: estimated glomerular filtration rate
ERP: effective refectory period
FBS: fetal bovine serum
FDR: false discovery rate
gp130: glycoprotein 130
IL-6: interleukin-6
IL-6Rα: IL-6 receptor α-subunit
JAK: Janus Kinase
KO: knockout
LA: left atrium
logFC: log fold change
LPS: lipopolysaccharide
MMP: matrix metalloproteinase
RA: right atrium
RIP: RNA immunoprecipitation
RKPM: reads per kilobase of transcript per million mapped reads
Smad: SMA and MAD-related protein
STAT3: signal transducer and activator of transcription 3
Sorbs2: Sorbin and SH3 domain-containing protein 2
TGF-β1: transforming growth factor β1
TIMP: tissue inhibitor of metalloproteinase
WT: wild type

---

**Table S1.** The Baseline Characteristics of Study Cohort.

|  | **Non-DM<br>(n=36)** | **DM<br>(n=32)** | ***p*- value** |
|---|---|---|---|
| Male, n (%) | 27 (75.00%) | 22 (68.75%) | 0.7859 |
| Age, years | 65.25±10.76 | 66.41±9.68 | 0.6448 |
| BMI, kg/m<sup>2</sup> | 28.47±5.28 | 31.70±3.78 | 0.0059 |
| Fasting blood glucose, mg/dL | 101.08±10.78 | 150.94±31.25 | <0.0001 |
| Heart rate, bpm | 70.81±14.62 | 72.56±11.58 | 0.5893 |
| SBP, mmHg | 127.00±24.03 | 133.80±17.94 | 0.2021 |
| DBP, mmHg | 77.28±17.07 | 77.44±13.36 | 0.9663 |
| Hypertension, n (%) | 26 (72.22%) | 27 (84.38%) | 0.2571 |
| Hyperlipidemia, n (%) | 23 (63.89%) | 24 (75.00%) | 0.4317 |
| Arrhythmia, n (%) | 18 (50.00%) | 15 (46.88%) | 0.8130 |
| Persistent or paroxysmal atrial fibrillation, n (%) | 8 (22.22%) | 8 (25.00%) | 1.0000 |
| Valvular disease, n (%) | 8 (22.22%) | 6 (18.75%) | 0.7720 |
| Cardiomyopathy, n (%) | 2 (5.89%) | 2 (6.25%) | 1.0000 |
| Obstructive sleep apnea syndrome, n (%) | 6 (16.67%) | 10 (31.25%) | 0.2517 |
| LVEF (%) | 56.33±7.07 | 53.26±11.78 | 0.1246 |
| eGFR, ml/min/BSA | 81.19±20.59 | 76.14±21.43 | 0.4462 |

Data are presented as mean ± standard deviation (SD) or patient numbers (n). Statistical significance was assessed using Student’s t-test or Fisher’s exact test. BMI, body mass index; SBP, systolic blood pressure; DBP, diastolic blood pressure; OSAS, obstructive sleep apnea syndrome; LVEF, left ventricular ejection fraction; eGFR, estimated glomerular filtration rate.

